# *Phytophthora ramorum* Variant Abundance is Driven by Sporulation Potential and Environmental Optimums

**DOI:** 10.64898/2026.12.09.762872

**Authors:** Adam R. Carson, Jared M. LeBoldus

## Abstract

Sudden oak death (SOD) is a plant disease caused by the oomycete pathogen *Phytophthora ramorum*, which was introduced to the mixed conifer forests of coastal California and southwestern Oregon, and has led to widespread tree mortality. The production of asexual zoospores borne in sporangia is the primary mode of transmission of this pathogen on the landscape. The EU1 and NA1 populations of *P. ramorum* within the forests of Oregon are clonal, yet some isolates diverge from the dominant clone, generating novel genotypes and genetic diversity within each lineage. To evaluate potential drivers of variant abundance within both the NA1 and EU1 Oregon populations, the sporulation capacity, aggressiveness, mycelial growth, and temperature optimums were compared. Forty fully-sequenced *P. ramorum* isolates, representing dominant and divergent genotypes from the first five years of the SOD outbreaks, were grown on artificial media and used to inoculate tanoak leaves (*Notholithocarpus densiflorus*) in growth chambers set to 6℃, 11℃, and 16℃. For each isolate, total growth, rate of growth, lesion area, and sporangia production were measured. Across all isolates and temperatures, divergent genotypes from the NA1 population produced the lowest values for all phenotypic traits tested. The effect of lineage was significant for growth, sporulation, and lesion area. Within each lineage, significant differences in genotype was observed among NA1 isolates but not among the EU1 isolates. Across all groups, sporulation and lesion area increased with increasing temperatures with the exception of divergent genotypes within the NA1 population.

## Introduction

The oomycete plant pathogen, *Phytophthora ramorum* De Cock & Man in ’t Veld is the causal agent of the disease Sudden Oak Death (SOD). This pathogen infects trees in the coastal forests of California and Oregon, as well as forests in the United Kingdom, and Europe (Brasier et al. 2004; Goheen et al. 2002; Rizzo et al. 2002). *Phytophthora ramorum* is capable of infecting over 130 species of plant (Rizzo et al. 2002) and causes a leaf blight known as ramorum blight. Infection is not lethal to most hosts (Rizzo and Garbelotto 2003). However, *P. ramorum* causes rapid tree mortality in certain species, particularly tanoak (*Notholithocarpus densiflorus* Hook. & Arn.) and coast live oak (*Quercus agrifolia* Nee) (Davidson et al. 2003; Rizzo and Garbelotto 2003). Twig and foliage infections result in the development of necrotic lesions, discoloration of the vascular tissue, and shoot dieback; while infections of the stem lead to bleeding cankers and cambial lesions (Davidson et al. 2002; Garbelotto et al. 2001; Hansen et al. 2008; Rizzo et al. 2002). This heterothallic pathogen requires the presences of two distinct mating types (A1 & A2) to produce sexual oospores (Werres et al., 2001; Werres and Kaminski 2005). However, the forest populations of *P. ramorum* in the United States are clonal, likely due to the geographic isolation of mating types (Vercauteren et al. 2011), and thus reproduction is typically restricted to asexual sporangia (containing motile zoospores) and chlamydospores, which germinate and produce sporangia. However, recently in a British Columbia nursery, an NA2-EU1 hybrid was detected (Hamelin et al. 2022).

Despite the rare sexual recombination, genotypic diversity exists within the NA1 and EU1 forest populations in Oregon (Cauldron et al. 2025, Prospero et al. 2007). It has been proposed that the genetic structure within epidemic populations of *P*. *ramorum* may be driven by phenotypic selection of novel genotypes (Dale et al. 2019). However, correlations between phylogenetic distance and phenotype within populations have yet to be tested. Forest populations of *P. ramorum* in Oregon are composed of a single dominant genotype that is common across the range of the pathogen and multiple infrequently-distributed divergent genotypes that are less common (Carleson et al. 2021, Cauldron et al. 2025, Hansen et al, 2008; Prospero et al., 2007). Although, the drivers of genetic structure in forest populations are unclear, and the relationship between selection on fitness and changes in genetic diversity remains untested. For example, numerous studies have used phenotypic traits to distinguish and characterize the lineages of *P. ramorum* (Elliot et al 2011; Franceschini et al. 2014; Garbelotto et al. 2020; Manter et al. 2010; O’Hanlon et al. 2017; Peterson et al. 2020; Sønreli et al. 2021; Vercauteren et al. 2011; Werres and Kaminski, 2005). This can includes assessing the rate of colony growth and morphology of cultured isolates (Elliot et al 2011; O’Hanlon et al. 2017). Elliot et al. (2011) found that isolates belonging to NA1 exhibited a wider range of growth rates compared to EU1 isolates, and that this variation was driven by the occurrence of non-wildtype isolates. Further, O’Hanlon et al. (2017) observed a slower rate of growth among NA1 isolates compared to EU1 isolates. However, to the best of our knowledge, no study to date has correlated these findings with genomic differences among isolates from forest populations.

Evaluations of growth, sporulation potential, and aggressiveness of *P. ramorum* have been analyzed *in planta* on a large number of hosts, and the variability between the NA1 and EU1 lineages is well-documented (Garbelotto et al. 2020; Manter et al. 2010; Peterson et al. 2020; Sønreli et al. 2021; Vercauteren et al. 2011). Sporulation potential is quantified by counting the number of sporangia produced, while aggressiveness is generally a measure of necrotic tissue. Differences in sporulation and aggressiveness are due, in part, to genetic variation among host genotypes (Garbelotto et al. 2020), which can influence the infection and disease progress (Sønreli et al. 2021). However, the significance of genomic differences among and within lineages of *P. ramorum* on sporulation and aggressiveness are not well-understood. Additionally, despite the broad range of host species susceptible to infection, tanoak is the most epidemiologically important host associated with SOD in Oregon (Hansen et al., 2008). Hence, a further characterization of the NA1 and EU1 Oregon populations using both genotypic and phenotypic methods is needed to assess their implications on tanoak infection and disease epidemiology.

Various studies have assessed temperature optimums for growth and reproduction of *P. ramorum* (Englander et al., 2006; Peterson et al., 2020; Werres et al. 2001). While the ideal temperature for mycelial growth of most isolates is thought to be 20°C (Werres et al. 2001), sporangia production has been found to occur between 10-30°C for North American (NA) lineages and 6-26°C for European (EU) lineages (Englander et al. 2006). Additionally, Peterson et al. (2020) found that Oregon forest isolates from the EU1 population produced sporangia at cooler temperatures, compared to isolates from the NA1 population, on inoculated rhododendron leaves. Reproduction and dispersal of sporangia are reliant on rainfall and wind-driven rain (Davidson et al. 2005). Further, precipitation in southwestern Oregon is seasonal, with the majority of rainfall occurring during the cooler winter months with very little precipitation during the warm dry months. Thus, a further investigation of the ideal temperatures for infection and sporulation of the Oregon forest populations on tanoak is needed to assesses if selection based on temperature optimums is occurring.

The overall goal of this study was to better understand the relationship between variant abundance and phenotypic variation within the NA1 and EU1 Oregon forest populations of *P. ramorum*. By examining the growth of 40 isolates of *P. ramorum* cultured on artificial growth media, and inoculating tanoak leaves with these same isolates, this study aimed to: (i) evaluate the differences in mycelial growth between dominant and divergent mitotically-generated genotypes of *P. ramorum* from the Oregon forest NA1 and EU1 populations; and (ii) investigate the variability in sporulation potential of these genotypes, and the effect of temperature on disease development.

## Materials and Methods

### Isolate selection

Samples were selected from a collection of 294 *P. ramorum* isolates sequenced by Cauldron et al. (2025) that were collected from tanoak trees within the first five years of the NA1 and EU1 SOD outbreaks in Oregon. All 294 isolates were recovered, revived from long-term storage, and prepared for DNA extraction and whole genome sequencing (Cauldron et al. 2025). The high-quality SNPs were used to cluster isolates of each clonal lineage based on genetic distance and estimate a neighbor-joining tree of the population (Cauldron et al. 2025). The results of the phylogenetic analysis were used to select isolates for this study. Twenty isolates, from each of the NA1 and EU1 forest populations were selected, representing dominant (n = 10) and divergent (n = 10) genotypes (Table 1). Dominant genotypes with the shortest branch length from the center node were defined as Short-branch (SB) isolates. Divergent genotypes with the longest branch length form the center node were defined as Long-branch (LB) isolates.

**Table 1.** Detailed information for the *Phytophthora ramorum* isolates used for inoculations.

| **Lineage** | **Isolate ID** | **Genotype** | **Collection year** |
|---|---|---|---|
| NA1 | 4172.2 | SB | 2001 |
| NA1 | 4168.1 | SB | 2001 |
| NA1 | 2850 | SB | 2004 |
| NA1 | 2148 | SB | 2002 |
| NA1 | 4088.1 | SB | 2001 |
| NA1 | 4146.1 | SB | 2001 |
| NA1 | 9159 | SB | 2005 |
| NA1 | 9135 | SB | 2005 |
| NA1 | 2158 | SB | 2002 |
| NA1 | 4301 | SB | 2002 |
| NA1 | 9325 | LB | 2005 |
| NA1 | 4281 | LB | 2002 |
| NA1 | 1037.1 | LB | 2001 |
| NA1 | 2987 | LB | 2004 |
| NA1 | 9149 | LB | 2005 |
| NA1 | 1041 | LB | 2002 |
| NA1 | 5019 | LB | 2001 |
| NA1 | 2714 | LB | 2005 |
| NA1 | 9324 | LB | 2005 |
| NA1 | 9031 | LB | 2004 |
| EU1 | 15965 | SB | 2017 |
| EU1 | 16415 | SB | 2018 |
| EU1 | 16439 | SB | 2018 |
| EU1 | 15202 | SB | 2017 |
| EU1 | 16551 | SB | 2018 |
| EU1 | 15454 | SB | 2016 |
| EU1 | 15587 | SB | 2016 |
| EU1 | 16285 | SB | 2018 |
| EU1 | 15295 | SB | 2017 |
| EU1 | 15953 | SB | 2017 |
| EU1 | 16976 | LB | 2019 |
| EU1 | 16688 | LB | 2019 |
| EU1 | 16753 | LB | 2018 |
| EU1 | 15586 | LB | 2016 |
| EU1 | 15790 | LB | 2017 |
| EU1 | 16226 | LB | 2018 |
| EU1 | 16827 | LB | 2018 |
| EU1 | 16287 | LB | 2018 |
| EU1 | 15765 | LB | 2017 |
| EU1 | 16381 | LB | 2018 |

### Isolate revival and growth measurements

All isolates were revived from mycelial plugs stored in 2 mL cryogenic vials (Thermo Scientific™ Nalgene™, Thermo Fisher Scientific, Waltham, MA, USA) containing approximately 1500 µL sterile deionized water; some vials also contained a sterilized hemp seed. One to five plugs per vial were placed on to fresh CARP (17g/L Difco™ corn meal agar [Becton, Dickinson and Company, Sparks, MD, USA] amended with 20 mg/L Na-natamycin [Delvo®Cid XT1, DSM Food Specialties B.V., The Netherlands] 200 mg/L Na-Ampicillin [VWR International, LLC, Wayne, PA, USA], 10 mg/L Rifamycin [MP Biomedicals, LLC, Solon, OH, USA]). After 10 days of growth at 18 °C, each isolate was subcultured onto 3 separate plates containing V8 agar (15 g/L Bacto™ agar [Becton, Dickinson and Company], 66 mL/L V8 Vegetable Juice [Campbell Soup Company, Camden, NJ, USA]) and incubated at 18 °C. For each isolate, growth was recorded from all three plates along 4 perpendicular radii extending from a 5 mm-diameter plug at the center of the plate on day 2, day 5, and day 8. A perpendicular mark along each radii, at the outer most extent of the mycelial growth, was drawn using a stereomicroscope (MZ6, Leicia Microsystems, Wetzlar, Germany) with an ultra-fine point marker. The distance from the center of the plug to the inner edge of each growth marking was measured and used to calculate mean rate of growth (mm/day) and mean final area (mm²). The cultured isolates were then used to artificially inoculate tanoak leaves on day 9.

### Leaf inoculations and sporulation

The sporulation experiment was conducted in the summer of 2021. A total of 95 potted and maintained tanoak trees, grown for 3 and a half years from acorns were used as a source of leaves. Leaves selected at random were inoculated with the 40 previously described *P. ramorum* isolates, and incubated for two weeks at 6°C, 11°C, and 16°C with daily misting of deionized water (8 leaves per isolate per temperature). Incubator temperatures were calibrated and monitored using data loggers (HOBO MX2301A, Onset Computer, Bourne, MA, USA). In addition, 84 leaves were mock-inoculated with sterile agar plugs (4 leaves per temperature per inoculation trial). Inoculations were conducted by puncturing each leaf at a single point near the midrib with a sterile dissection needle and placing a 5 mm-diameter plug of agar colonized by *P. ramorum* directly over the wound. Inoculated leaves were placed on folded wire mesh props (approximately 35 cm x 27 cm x 8 cm) contained in plastic clip boxes (Sterilite Corporation, Townsend, MA, USA). Inoculated leaves were incubated for 14 days at the temperatures described above.

Following incubation, sporangia were captured and leaves were scanned to estimate lesion area. Initially, agar plugs were removed and leaves were placed in 50 mL falcon tubes (VWR International, LLC, Radnor PA, USA) filled with 45 mL of deionized water. The tubes were agitated for 10 minutes at 200 rpm on an orbital shaker to dislodge sporangia. Sporangia were captured by filtering the water through a 180 µm sieve and vacuum filtration apparatus containing a 47 mm diameter, 5.0 µm pore size polycarbonate membrane filter (Sterlithech™, Sterlithech Corporation, Aubrun, WA, USA). Following filtration, leaves were scanned at a resolution of 180 dpi and analyzed with ASSESS 2.0 software (American Phytopathological Society, St. Paul MN, USA), to estimate necrotic area. A subset of leaves was randomly selected and symptomatic tissue was plated on CARP media and incubated at 18°C to confirm *P. ramorum* infection (one leaf per isolate and control per temperature n = 141). Additionally, any inoculated leaves without symptoms were also plated on CARP to confirm infection.

The sporulation estimates were determined following the methods of Søndreli et al. 2021. The polycarbonate filters used to capture sporangia were transferred to empty Petri dishes and sporangia from each inoculation were counted. The area of deposition on each membrane filter was covered with a few drops of lactoglycerol and a glass coverslip was positioned in the middle of the filter. Sporangia were counted along two diagonal transects (37mm by 0.4mm) using a compound microscope at 40X magnification (ECLIPSE Ci, Nikon Instruments Inc, Melville, NY, USA). The total number of sporangia per filter was estimated using the transect counts to calculate the number of sporangia captured within the area of deposition.

### Data analysis

All statistical analyses were conducted in R 4.2.1 (R Core Team 2022). The Tidyverse packages dpylr 2.2.1, tibble 3.1.7, and tidyr 1.2.0 were used for data organization (Wickham et al. 2019). Visualizations were generated with packages ggplot2 3.3.6, and ggh4x 0.2.1 (Tvan den Brand 2021). The linearity, normality, and homoscedasticity of the data were assessed using package stats (R Core Team 2022), and data dispersion was evaluated using package AER (Kleiber and Zieleis 2008). To test for multicollinearity due to correlated predictor variables, the variation inflation factors for the predictors in all regression models were calculated using the package car (Fox and Weisberg 2019). Significance was evaluated at an α = 0.05.

In two separate analyses, linear regression modeling for mixed effects was used to analyze the growth rate and final growth area response variables using the package stats 4.2.1 (R Core Team 2022). In each model the fixed effects of lineage, genotype, and the interaction of lineage by genotype were tested. The random effect of replicate was also included in each model. A likelihood ratio chi-squared test was used to assess the significance of each variable in the final models. Standard errors and pairwise comparisons were estimated using R package emmeans (Lenth et al. 2022).

Sporulation and lesion area were analyzed using two separate approaches. Initially, to analyze the fixed effects of lineage, genotype, and temperature, as well as the interactions of lineage by genotype, lineage by temperature, genotype by temperature, lineage by genotype by temperature, and the random effect of replicate the complete data set was used. Subsequently, the data was subdivided and each lineage was analyzed separately with the fixed effects of genotype, temperature, the interaction of genotype by temperature, and the random effect of replicate. For both sporulation analyses the response variable was modeled with a negative binomial distribution with the package MASS (Venables and Ripley 2013). Model selection, for both analyses was conducted to test the significance of each parameter using a likelihood ratio chi-squared test. The magnitude of the default z-test from the MASS package was used to determine the order of testing. Following model selection, the standard errors and pairwise comparisons of the means were estimated using the R package emmeans. A beta regression modeling approach (Ferrari & Cribari-Neto 2004) was implemented to analyze the lesion area results as proportion lesion area (PLA) using package betareg 3.1-4 (Ferrari and Cribari-Neto 2004), and model selection was conducted as described above.

## Results

### Growth measurements

Overall the results were similar regardless of the response variable, total growth area or growth rate, used in the analysis with differences in the final model for each response variable. For the total area of growth model, the main effect of lineage (p <0.0001) was significant whereas the effects of genotype (p = 0.0586) and replicate (p = 0.9129) were not. However, there was a significant lineage by genotype interaction (p = 0.0007). The NA1 isolates (n = 60) had an average total growth area of 764 ± 65.7 mm² compared to a total growth average of 1052 ± 18.8 mm² for the EU1 isolates (n = 60). The NA1 SB isolates (n = 30) had a greater average growth area compared to the NA1 LB isolates (n = 30), and the differences in means between genotypes was significant within this lineage (Fig. 1; Table 2). While the EU1 LB isolates (n = 30) had the highest average growth area of all four groups, the mean differences between genotypes was not significant for these isolates (Table 2).

**Figure 1.**
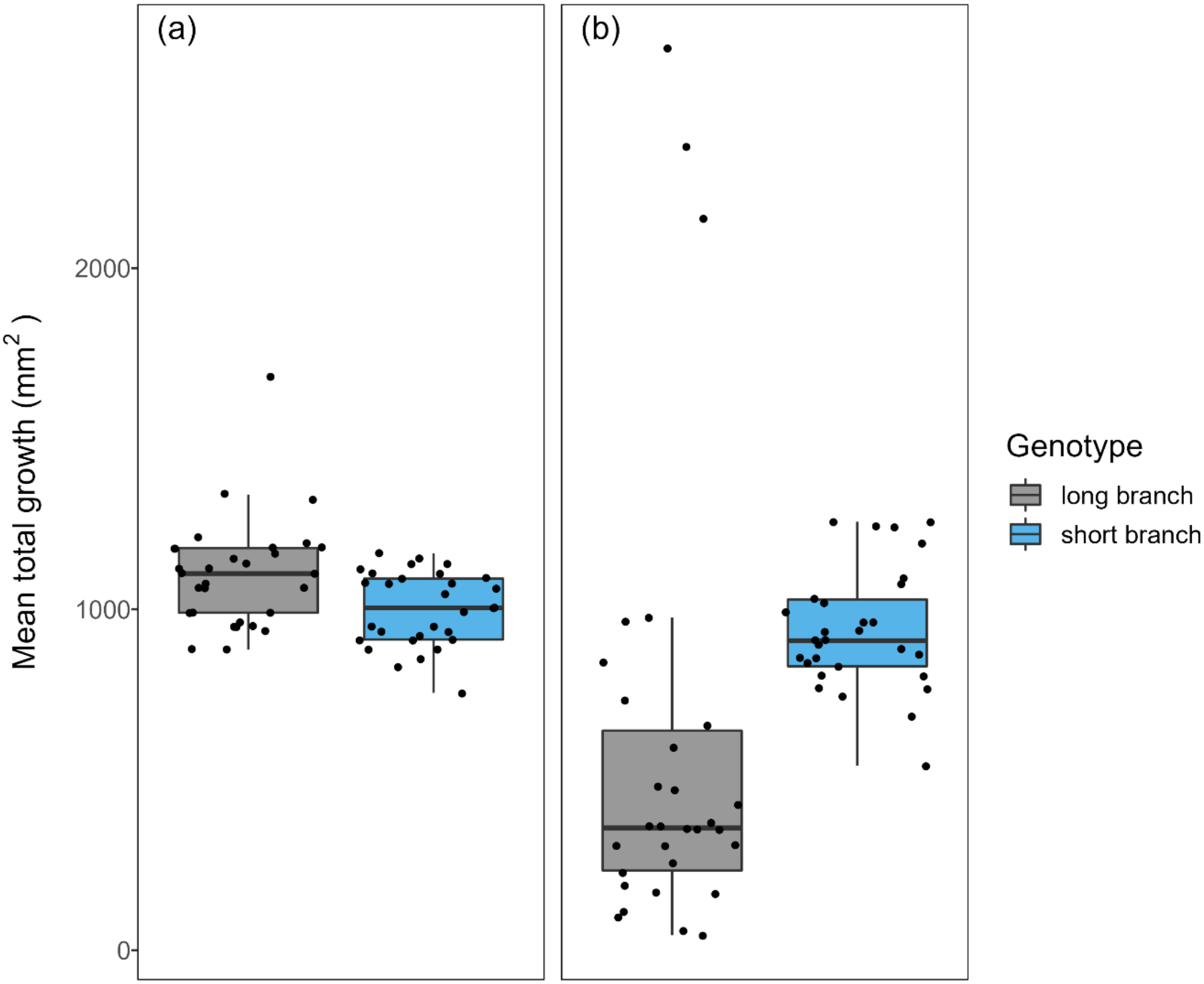
Box and dot plots showing total growth area for EU1 (a) and NA1 (b) grouped by genotype.

**Table 2.**
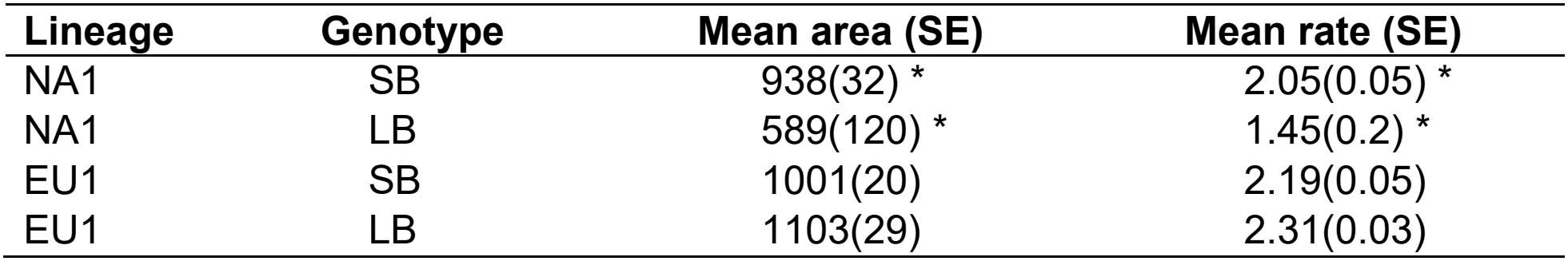
Mean total growth area and mean growth rate from 40 *P. ramorum* isolates. * indicate significantly different means between genotypes within each lineage (α = 0.05).

| **Lineage** | **Genotype** | **Mean area (SE)** | **Mean rate (SE)** |
|---|---|---|---|
| NA1 | SB | 938(32) * | 2.05(0.05) * |
| NA1 | LB | 589(120) * | 1.45(0.2) * |
| EU1 | SB | 1001(20) | 2.19(0.05) |
| EU1 | LB | 1103(29) | 2.31(0.03) |

In contrast, for the growth rate model the main effects of lineage (p < 0.0001), genotype (p = 0.0113), as well as the interaction of lineage by genotype (p = 0.0002) were significant. Whereas there was no effect of replicate (p = 0.6826) on growth rate. The NA1 isolates (n = 60) had a growth rate average of 1.75 ± 0.10 mm²/day, compared to an average growth rate of 2.25 ± 0.03 mm²/day for the EU1 isolates (n = 60). Similar to the results for total growth area, the NA1 SB isolates (n = 30) had a greater average growth rate compared to the NA1 LB isolates (n = 30), and pairwise comparisons of the means for genotype was significant for these isolates (Fig. 2; Table 1). The EU1 isolates had the highest average growth rate overall (Fig. 1), but the mean differences between genotypes was not significant for this lineage (Table 2).

**Figure 2.**
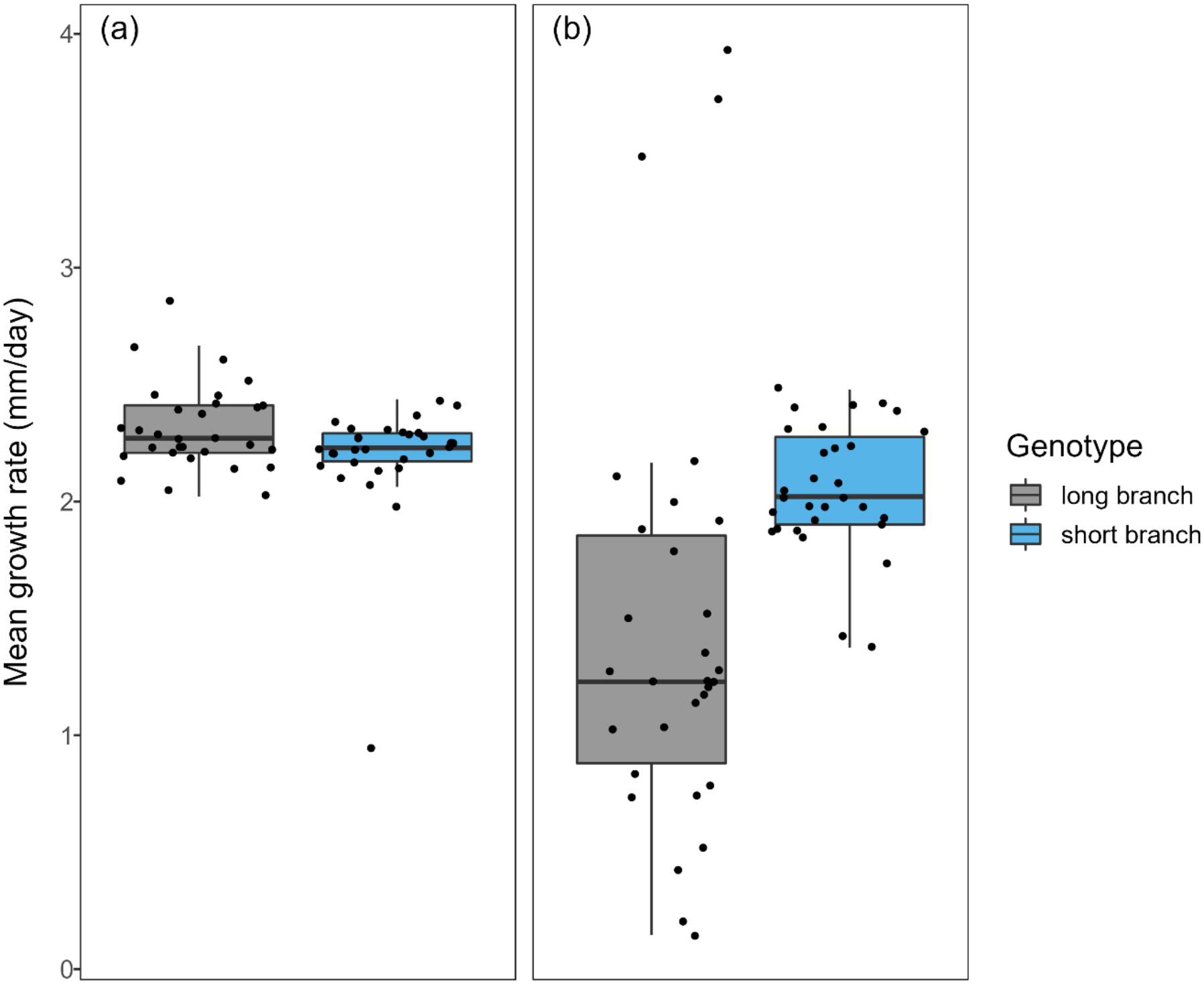
Box and dot plots showing growth rate for EU1 (a) and NA1 (b) grouped by genotype.

### Sporulation, all isolates

The initial analysis of sporulation across all isolates revealed that the main effects of lineage (p <0.0001), genotype (p <0.0001), and temperature (p <0.0001) affected sporulation regardless of lineage. Additionally, the interaction of lineage by genotype (p <0.0001), lineage by temperature (p = 0.0078), and the interaction of genotype by temperature (p = 0.0018) all had a significant effect on sporulation. However, the three-way interaction of lineage by genotype by temperature had no effect on sporulation (p = 0.0654). There was no effect of replicate (p = 0.0950).

### Sporulation by lineage

In the second analysis where the effect of genotype, temperature, and the interaction of genotype and temperature were analyzed separately for each lineage the final models were different. For the NA1 isolates, there was no effect of genotype (p = 0.0588); however, there was a significant effect of temperature (p <0.0001), replicate (p = 0.0152) and genotype by temperature (p = 0.00023). In contrast, there was no effect of genotype (p = 0.2598), replicate (p = 0.9588) or the interaction of genotype by temperature (p = 0.2600) on sporulation of the EU1 lineage. However, the main effect of temperature was significant (p < 0.0001) for these isolates. Cumulatively, the NA1 inoculations (n = 480) produced a significantly (p = 0.0173) larger numbers of total sporangia (Fig. 3) compared to inoculations with EU1 isolates (n = 480). Across all temperatures, an average of 5135 ± 471 sporangia was produced by the NA1 isolates compared to an average of 4193 ± 256 sporangia captured from leaves inoculated with EU1 isolates. However, the NA1 SB infected leaves (n = 240) produced the greatest counts of sporangia, and the NA1 LB infected leaves produced the fewest sporangia across all three temperatures (Fig. 3; Table 3). Additionally, pairwise comparisons between the means of NA1 SB and NA1 LB were significant across temperatures (Table 3). Whereas, pairwise comparisons between the means of EU1 SB and EU1 LB were not significant at any temperature (Table 3).

**Figure 3.**
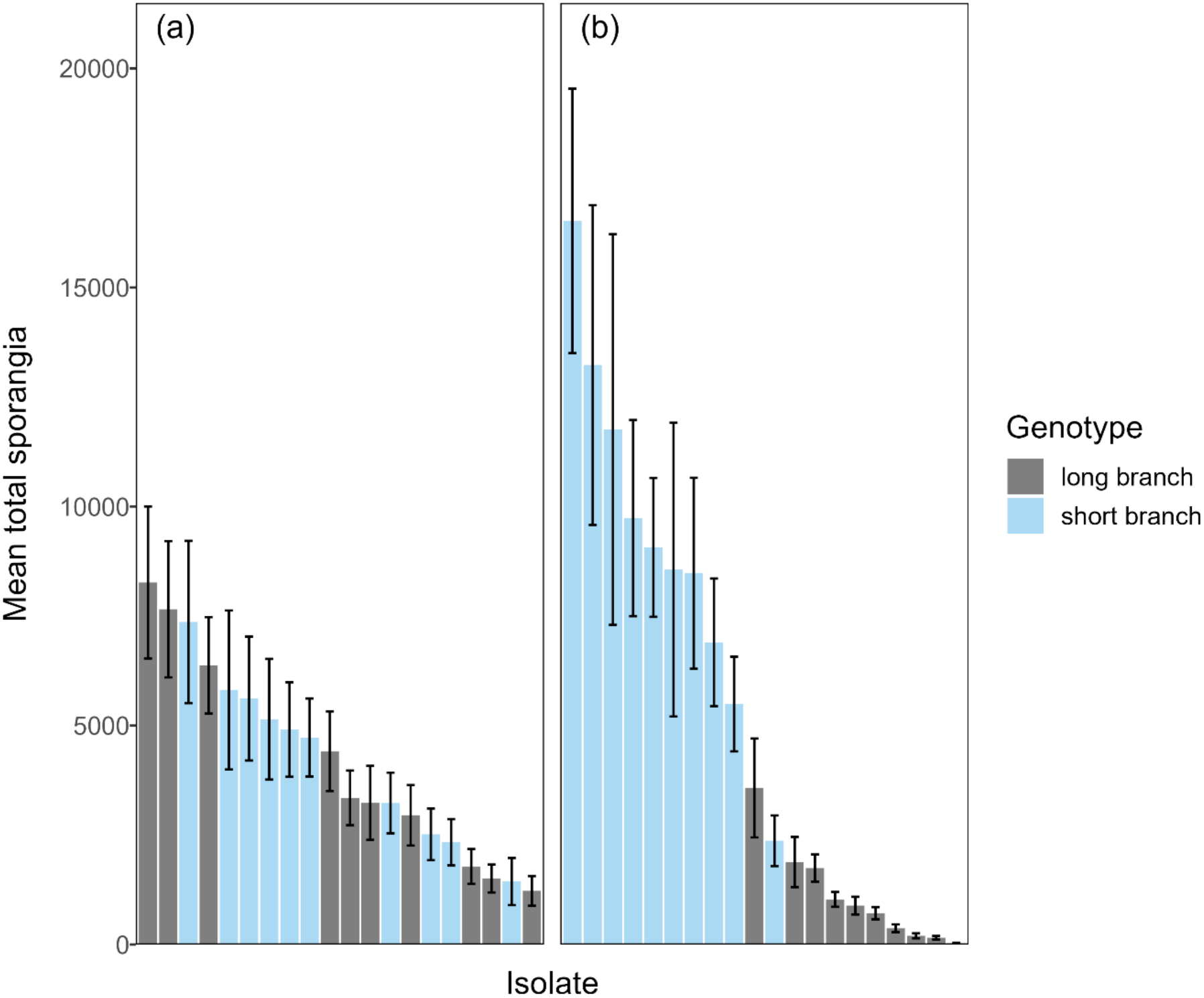
Bar plots of mean total sporangia by isolate for EU1 (a) and NA1 (b) post incubation at three temperatures (6°C, 11°C, & 16°C). Error bar represent standard error.

**Table 3.** Mean total sporangia captured from 960 artificially inoculated tanaok leaves (80 leaves per lineage, genotype and temperature) and incubated at three temperatures for 14 days.

| **Lineage** | **Genotype** | **Mean total sporangia (SE)** |  |  |
|  |  | **6ºC** | **11ºC** | **16ºC** |
|---|---|---|---|---|
| NA1 | SB | 1720(210) a* | 8644(896) b* | 17267(2056) ab* |
| NA1 | LB | 373(71) a* | 1498(316) b* | 1307(290) b* |
| EU1 | SB | 669(61) a | 4168(525) b | 8091(843) ab |
| EU1 | LB | 793(126) a | 4169(561) b | 7265(670) ab |

Across all groups, regardless of lineage, sporulation increased with increasing temperatures, with the sole exception of the NA1 LB isolates (Fig. 4), although temperature was significant for all groups (Table 3). While the sporangia counts for the NA1 LB isolates were significantly different between 6°C and 11°C, there was no difference in sporulation between 11°C and 16°C for this group (Table 3). However, the NA1 LB isolates produced greater numbers of sporangia at both 11°C and 16°C compared to 6°C (Table 3).

**Figure 4.**
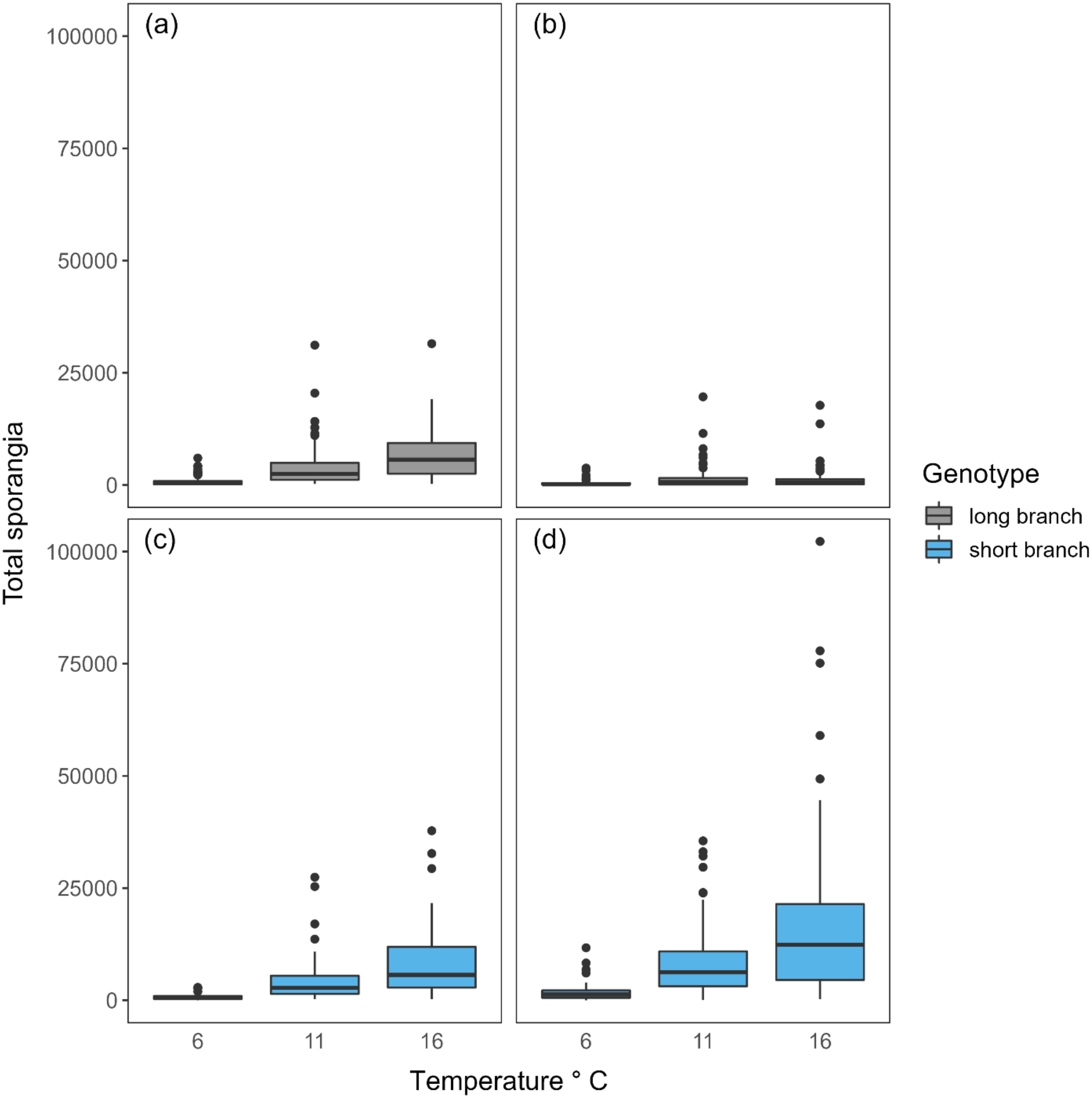
Box plots of mean total sporangia by temperature grouped by lineage and genotype; EU1 long-branch (a), NA1 long-branch (b), EU1 long-short (c), NA1 long-short (d)

### Proportion lesion area, all isolates

For the initial combined analysis, including isolates from both lineages, the main effects of lineage (p < 0.0001) and temperature (p < 0.0001) had an effect on PLA whereas there was no effect of genotype (p = 1) or replicate (p = 0.5198). The two-way interactions of lineage by genotype (p < 0.0001), lineage by temperature (p = 0.0179), genotype by temperature (p = 0.0254), and the three-way interaction between lineage, genotype, and temperature (p = 0.0086) effected PLA. However, the three-way interaction was excluded from the final model due multicollinearity (variance inflation factors > 25).

### Proportion lesion area by lineage

In the second analysis, where each lineage was modeled independently, there was no effect of genotype (p = 1) on the PLA of NA1 isolates. Whereas the main effect of temperature (p < 0.0001), and the interaction of genotype by temperature (p < 0.0001), influenced the PLA of NA1. For the EU1 isolates there was no effect of genotype (p = 1.000), temperature (p = 1.000), replicate (p = 0.6356), or the genotype by temperature interaction (p = 0.8949) on PLA. The mean PLA across all temperatures for inoculations with NA1 isolates (n = 480) was 0.051 ± 0.005, compared to a mean of 0.108 ± 0.007 for inoculations with EU1 isolates (n = 480). Leaves infected with NA1 SB isolates had greater PLA compared to those infected with NA1 LB isolates, and mean genotype differences were significant at all three temperatures in NA1 (Fig.5; Fig. 6; Table 4). In comparison, there was no differences between genotypes at any temperature for EU1 isolates (Fig. 6; Table 4). The pairwise comparisons between temperatures were significant for the NA1 SB isolates at all three temperatures, but no temperature differences among the LB NA1 isolates were detected (Table 4). Similarly, the EU1 SB isolates had significantly different PLA at all three temperatures, but only a difference in means at 6°C for the LB EU1 isolates. PLA increased with increasing temperatures for SB isolates in both lineages (Fig. 5), but increasing temperature had no effect on the NA1 LB isolates, and there was no difference between 11°C and 16°C for the EU1 LB isolates (Table 4).

**Figure 5.**
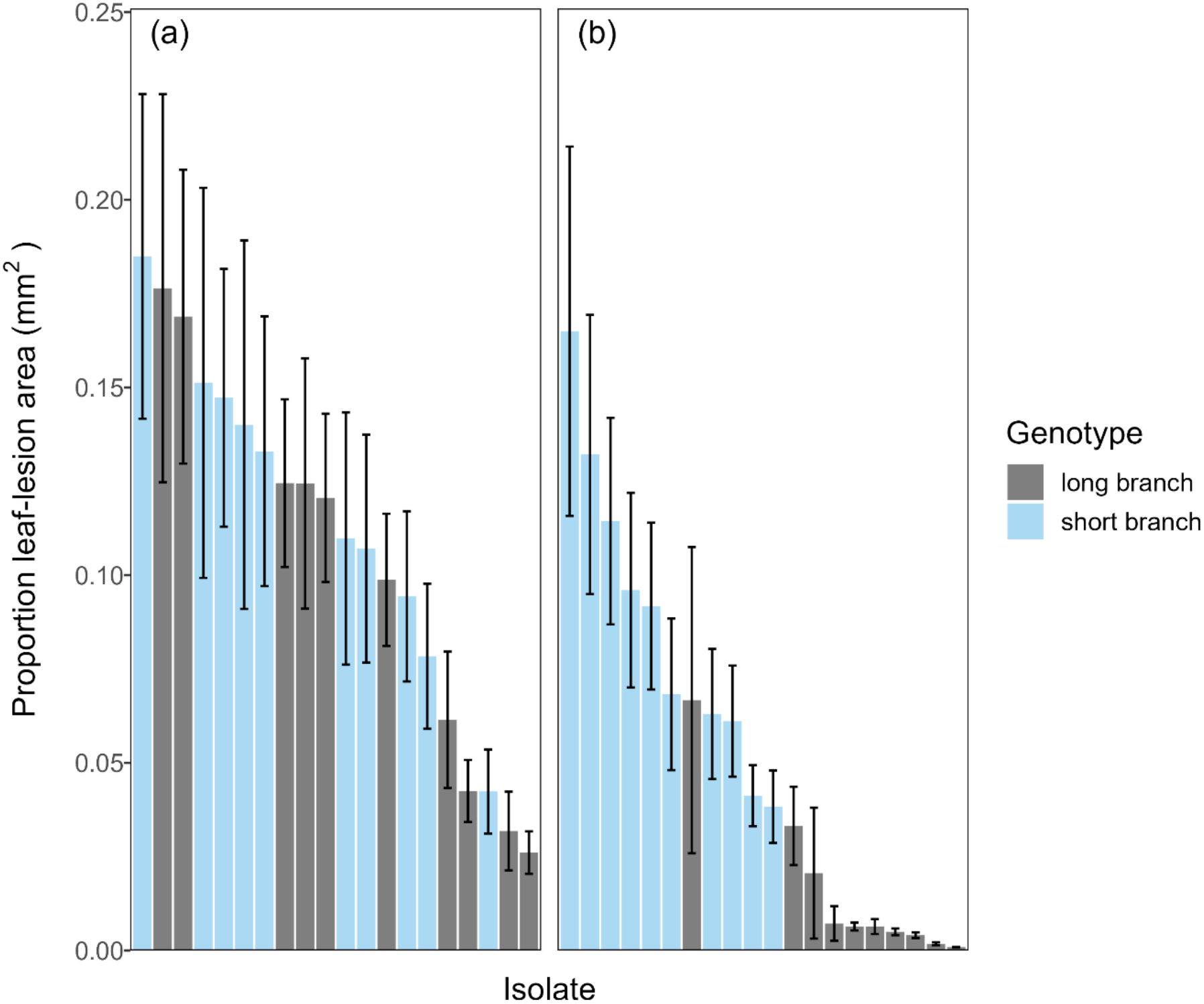
Bar plots of mean proportion leaf-lesion area by isolate for EU1 (a) and NA1 (b) post incubation at three temperatures (6°C, 11°C, & 16°C). Error bars represent standard error.

**Figure 6.**
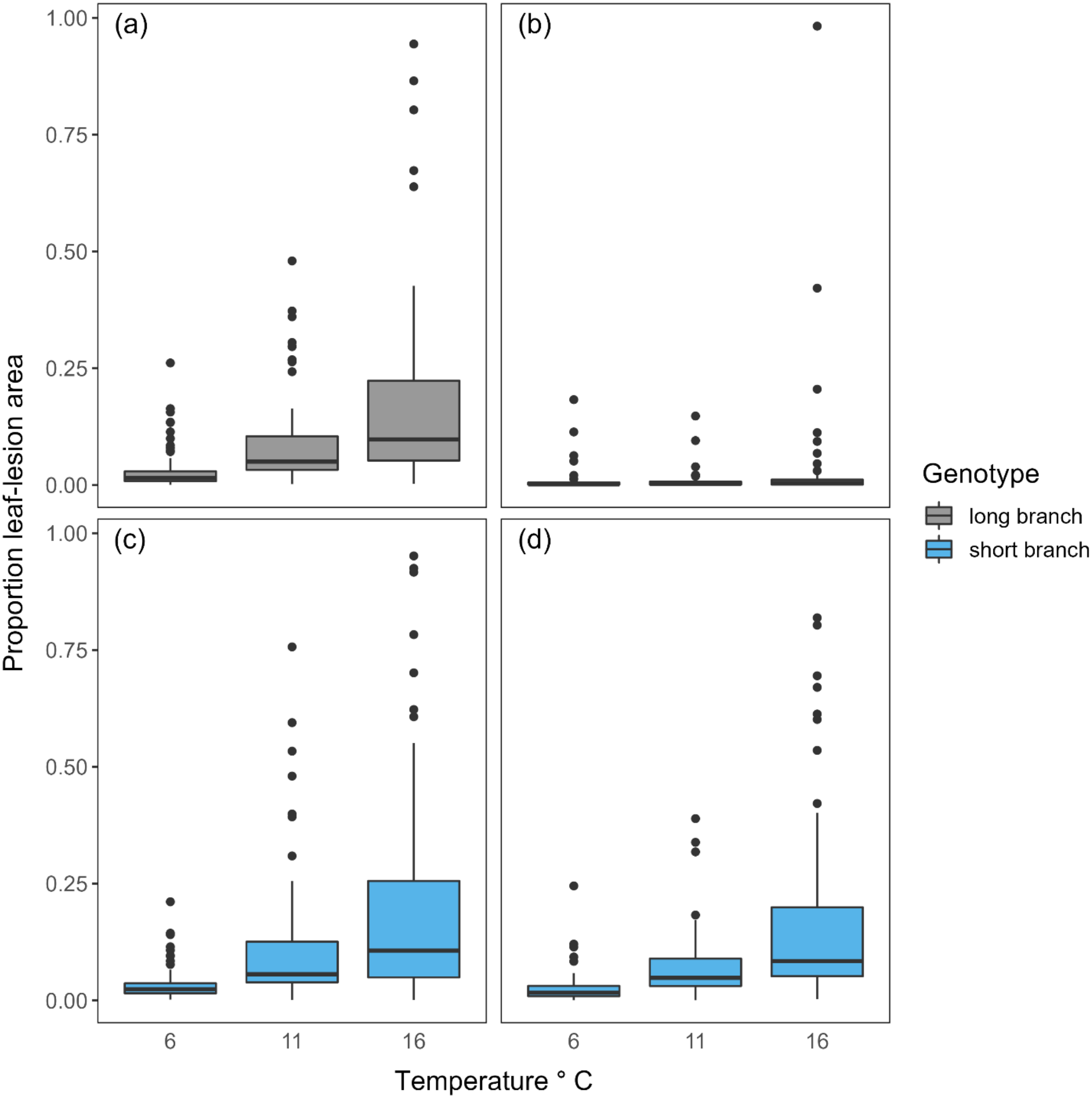
Box plots of mean proportion leaf-lesion area by temperature grouped by lineage and genotype; EU1 long-branch (a), NA1 long-branch (b), EU1 short-branch (c), NA1 short-branch (d)

**Table 4.** Mean proportion leaf-lesion area from 960 artificially inoculated tanaok leaves (80 leaves per lineage, genotype and temperature) and incubated at three temperatures for 14 days.

|  |  | **Mean proportion leaf-lesion (SE)** |  |  |
| **Lineage** | **Genotype** | **6ºC** | **11ºC** | **16ºC** |
|---|---|---|---|---|
| NA1 | SB | 0.026(0.4) a* | 0.070(0.8) b* | 0.165(2.1) ab* |
| NA1 | LB | 0.008(0.3) a* | 0.008(0.2) a* | 0.029(1.4) a* |
| EU1 | SB | 0.034(0.4) a | 0.109(1.5) b | 0.213(2.6) ab |
| EU1 | LB | 0.031(0.5) a | 0.936(1.1) b | 0.168(2.1) b |

## Discussion

While previous studies have found differences in growth rate between the NA1 and EU1 lineages of *P. ramorum* (Elliot et al. 2011; O’Hanlon et al. 2017), we show a novel correlation between a reduction in growth and greater phylogenetic distances within the NA1 population. We compared the growth rate and final growth area of isolates from the NA1 and EU1 clonal lineages collected from Oregon forest populations and demonstrate that isolates belonging to NA1 have a reduced rate of growth and final growth area compared to isolates belonging to EU1 (Fig. 3). The significant lineage and interaction effects in both growth models suggests that these results were driven by the differences in genotypes among the NA1 isolates. The wider range of growth rates observed in the NA1 group is consistent with the findings of Elliot et al. (2011), and the overall slower rate of growth among isolates belonging to the NA1 lineage was also observed by O’Hanlon et al. (2017). Additionally, the differences in growth observed between the LB and SB NA1 isolates in this study aligns with the variability noted by Elliot et al. (2011) between wildtype and non-wildtype isolates within this lineage. While the results of this study clearly indicate phenotypic differences within the NA1 population, corelating these findings with environmental optimums for these isolates could lend a better understanding about the greater ecosystem wide implications of the epidemic.

Morphological and phenotypic differences between and within lineages of *P. ramorum* have previously been identified (Garbelotto et al. 2020; Manter et al. 2010; Sønreli et al. 2021; Vercauteren et al. 2011). However, this is the first study to analyze correlations between fully-sequenced pathogen genomes and sporulation potentials. In this study, no relationship exists between genotype and sporangia production within the EU1 population, but genotype has a clear impact on the number of sporangia produced within the NA1 population (Fig. 4). The lineage inclusive model found significant interactions between lineage and genotype as well as temperature and genotype. However, considering that neither the main effect of genotype nor the interaction of genotype and temperature affected sporangia production in EU1 it is likely that these interactions were driven by the influence of genotype among the NA1 isolates.

The difference in sporulation between lineages was due to the wider range of sporangia counts among the NA1 isolates. The greater counts of sporangia produced by the NA1 isolates compared to the EU1 isolates is not consistent with the findings from previous work (Manter et al. 2010; Søndreli et al. 2021; Vercauteren et al. 2011). There are several possible explanations for this, the first being host material. Many assessments of *P. ramorum* sporulation potential have been conducted *in planta* with species other than tanoak. Genetic variation among the host genotypes at the species-level has been shown to lead to variations in host-pathogen interactions and subsequently differences in infection and disease progression (Garbelotto et al. 2020; Søndreli et al. 2021). Additionally, differences in sporangia production between lineages on artificially inoculated stems compared to leaves has been noted (Garbelotto et al. 2020). In their study, Garbelotto et al. (2020) reported no significant differences in mean sporangia production from inoculated stems between the NA1, NA2, and EU1 lineages, although NA1 produced a significantly greater number of sporangia compared to the other two lineages from inoculated leaves. Furthermore, the contrast between this study and previous work could be due to inoculum type (i.e.: mycelial vs zoospore suspension), which could impact the infection of host material and subsequent sporulation.

Artificial inoculations were performed at three different temperatures in order to assess temperature optimums for sporulation within and between lineages. Considering that pairwise comparisons found a significant difference in sporulation for the NA1 LB isolates between 6°C and 11°C only (Table 3), while sporulation increased with increasing temperatures for all other groups (Table 3), indicates that the NA1 LB isolates sporulate within a narrower temperature range. This corroborates the modeling results for NA1 (Table 3) in which the main effect of genotype was not significant but the interaction between genotype and temperature was. The overall observed differences in temperature between lineages is not consistent with Peterson et al. (2020). In their study, Peterson et al. (2020) found that Oregon EU1 forest isolates sporulated at cooler temperatures on average compared to NA1 forest isolates from artificially inoculated rhododendron leaves. In contrast, our study found that the NA1 isolates produced a greater mean number of sporangia at all three temperatures compared to EU1. Peterson et al. (2020) tested fewer isolates in total and noted that temperature optimums for sporulation were isolate dependent. The distinction in host species and selected isolates could help explain the differences observed between the two studies. A limitation of this experiment was that a maximum temperature for sporangia production was not reached. However, with the exception of NA1 LB, all groups produced the greatest number of sporangia at 20°C, and this is consistent with the temperature optimum for growth found by Werres et al. (2001).

The PLA from leaves inoculated with EU1 isolates was greater across all temperatures compared to those infected with NA1, indicating increased aggressiveness in EU1 overall. However, pairwise comparisons showed a reduction in lesion proportion for NA1 LB isolates compared to NA1 SB isolates at all three temperatures (Table 4) suggesting that the overall difference between lineages was driven by the effect of genotype with NA1. While modeling found no significant main effect of genotype across or within lineages (Table 4), modeling also resulted in no significant effects on PLA in EU1. This implies that the significant interactions observed in the lineage inclusive model of lineage by genotype, lineage by temperature, as well as genotype by temperature (Table 4) were driven by the main effect of temperature and the interaction of genotype by temperature within NA1.

Many studies have quantified necrotic tissue from plants infected with *P. ramorum* as a measure of aggressiveness to compare lineages (Elliot et al. 2011; Garbelotto et al. 2020; Peterson et al. 2020; Søndreli et al. 2021). Elliot et al. (2011) reported an increased aggressiveness in EU1 compared to NA1, as well as a reduced aggressiveness in non-wild type NA1 isolates, this is consistent with our study. However, other studies have reported inconsistent results for aggressiveness in the EU1 and NA1 lineages (Peterson et al. 2020; Søndreli et al. 2021). There are multiple possible explanations for these discrepancies. Firstly, the reduction of necrotic tissue in NA1 LB isolates from this study and reduced lesion size in non-wildtype NA1 isolates observed by Elliot et al. (2011) suggests that aggressiveness in this lineage varies by isolate, and as such isolate selection could have a significant impact on experimental findings. Secondly, many studies have found that aggressiveness within and between lineages varies by host, as well as between pathogen genotype and host (Elliot et al. 2011, Garbelotto et al. 2020; Peterson et al. 2020; Søndreli et al. 2021). While EU1 has primarily been found to be the more aggressive lineage compared to NA1, clearly there are limitations to assessing this phenotypic characteristic at the lineage-level, and the results of this study offer insight to the relationship between genotype and aggressiveness within lineages.

The NA1 and EU1 Oregon forest populations of *Phytophthora ramorum* are clonal and restricted to asexual reproduction, yet genotypic diversity exists within each lineage. Mitotic recombination leading to loss of heterozygosity (LOH) has been noted as a source of genotypic diversity in the absence of sexual reproduction for these pathogens (Dale et al. 2019; Lamour et al. 2012). Additionally, this loss of functionality in portions of the genome not shared by all isolates has been proposed as a mechanism for the rapid evolution or loss of pathogenicity genes (Dale et al. 2019). Additionally, Mandegar and Otto (2007) note that the rate of adaptation in asexual homozygous mutant populations could be comparable to that of sexual populations due to accelerated selection acting on the expression of recessive or novel alleles. However, the implications and causes of LOH in forest populations of *P. ramorum* are unclear.

It has been suggested that genotypic diversity within *P. ramorum* forest populations could be the result of selection acting on phenotypes, or due to the persistence of novel genotypes under epidemic conditions (Dale et al. 2019). The genetic structure observed by Cauldron et al. (2025) within the NA1 and EU1 Oregon forest populations (used for isolate selection in this study) could be the result of mitotic recombination leading to LOH. If an increase in phylogenetic distance between isolates is indeed correlated with a greater genomic content of LOH, the results from this study indicate a potential phenotypic correlation with LOH. This relationship between LOH and phenotypic variation is particularly conceivable for the NA1 isolates. The reduced growth and sporulation potentials of the NA1 LB isolates observed in this study suggests a selection on fitness, and potentially, a selection against isolates with greater LOH. While the less-fit isolates could potentially persist during epidemic periods, when more susceptible hosts are abundant, these pathogen genotypes could eventually be eliminated from the populations overtime leading to an overall reduction in genetic diversity.

Previous studies have used genotyped isolates of *P. ramorum* from forest populations to make inferences about epidemiology (Carelson et at. 2021, Prospero et al. 2007). Prospero et al. (2007) used microsatellite markers to genotype 272 isolates from Curry County forests and found that the population was dominated by a single widely-distributed genotype and 23 LB genotypes with a sporadic distribution. Similarly, Carelson et al. (2021) also used microsatellite markers to genotype isolates from the NA1 and EU1 lineages in Curry County forests and determined that most genotypes were not collected from the landscape in successive years. The findings from both of the aforementioned studies corroborate the reduction in fitness observed for the NA1 LB isolates in our study, and suggest that these genotypes will be eliminated from the wildland populations overtime. Furthermore, the dissimilarity in genetic diversity between the NA1 and EU1 forest populations in Curry County has been postulated to be the result of a contrast in the response speed of management and effectiveness in reducing population sizes between the two outbreaks (Cauldron et al. 2025). If indeed an increased lapse of time since introduction and a greater population size lead to the genetic diversification of the NA1 population in Curry County, our results indicate that such diversification is the consequence of an abundance of susceptible host genotypes and not due to the increased fitness of novel pathogen genotypes.

Epidemic dynamics are influenced not only by pathogen-host interactions but also by abiotic factors. Based on climate modeling, Venette and Cohen (2006) predicted a substantial expansion of favorable habitat for *P. ramorum* on the west coast of the United States by 2050, due to climate change. With shifting climatic conditions, pathogen genotypes with greater environmental tolerances are more likely to persist on the landscape compared less-plastic genotypes. Our results indicate that most genotypes from the Curry County NA1 and EU1 forest populations favor warmer temperatures, with the exception of the NA1 LB genotypes. Due to climate change, winter temperatures are predicted to increase at an exceptional rate (Pachauri et al. 2014). Considering that western Oregon receives the majority of its rainfall in the cooler months, a warming climate could be less-favorable for the narrower temperature range of the NA1 LB genotypes. Furthermore, while sporulation of *P. ramorum* is reliant upon precipitation, Venette and Cohen (2006) found that drought stress was not predicted to affect the change in distribution of this pathogen in the western United States. Warmer winter temperatures paired with a lack of drought stress would not only expand the habitable range of *P. ramorum* in Oregon, but could also support shifts in the population dynamics of the current forest epidemics.

The two dominant clonal lineages of *Phytophthora ramorum* in Oregon have had devastating impacts on the state’s southern coastal mixed conifer forests. While the two lineages are phylogenetically closely related, there are clear genomic and phenotypic differences between the two. This study leverages prior research to further our understanding of the relationships between phenotypic diversity and epidemic dynamics within each clonal lineage. Future research could focus on the potential driving factors for the genetic diversity observed within the Oregon NA1 forests population, and the implications these phenotypes may have on the adaptation and evolution of this clonal lineage. In particular, investigating the significance and causes of LOH in the NA1 forest population could help resolve unanswered questions regarding the role LOH plays in structuring the population of clonal pathogens in the landscape. Furthermore, this study utilized fully-sequenced genome isolates collected from the first five years of the NA1 and EU1 epidemics in Oregon. A follow up assessment using more recently collected and fully-sequenced isolates form the NA1 population is needed to test the relationship between genetic diversity and phenotypic variation found in this study.

## Acknowledgements

Thanks to Everett Hansen, Paul Reeser, Val Fieland, Caroline Press, Karan Fairchild and

Wendy Sutton for maintaining the P. ramorum collection and DNA extractions. Thanks to Alan

Kanaskie, Sarah Navarro, Randy Weise, Casara Nichols, Vimal Golding, and others for field sample collection. Thanks to Ebba Peterson and Kelsey Søndreli for their consultation and sharing their knowledge. We thank the Department of Botany and Plant Pathology for its support.

## Literature Cited

APHIS Lists of Proven Hosts of and Plants Associated with *Phytophthora ramorum*. https://www.federalregister.gov/documents/2007/02/27/07892/phytophthora-ramorum-quarantine-and-regulations. (accessed 26 January 2021)

Brasier, C. M., Denman, S., Rose, J., Kirk, S. A., Hughes, K. J. D., Griffin, R. L., Lane, C. R., Inman, A. J., and Webber, J. F. 2004. First report of ramorum bleeding canker on *Quercus falcata*, caused by *Phytophthora ramorum*. Plant Pathology 53:804–804.

Carleson, N. C., Daniels, H. A., Reeser, P. W., Kanaskie, A., Navarro, S. M., LeBoldus, J. M., and Grünwald, N. J. 2021. Novel Introductions and Epidemic Dynamics of the Sudden Oak Death Pathogen *Phytophthora ramorum* in Oregon Forests. Phytopathology® 111:731–740.

Cauldron, N. C., Daniels, H. A., LeBoldus, J. M., and Grünwald, N. J. 2025. Population Genomic Analysis of Two Independent Clonal Invasions of the Sudden Oak Death Pathogen into One Forest. Phytopathology® 115:1382–1391.

Cribari-Neto F., Zeileis A. 2010. Beta regression in R. Journal of Statistical Software 34:1–24.

Dale, A. L., Feau, N., Everhart, S. E., Dhillon, B., Wong, B., Sheppard, J., et al. 2019. Mitotic recombination and rapid genome evolution in the invasive forest pathogen *Phytophthora ramorum* ed. John W. Taylor. MBio. 10:e02452–18.

Davidson, J. M., Garbelotto, M., Koike, S. T., and Rizzo, D. M. 2002. First Report of *Phytophthora ramorum* on Douglas-Fir in California. Plant Disease 86:1274– 1274.

Davidson, J. M., Werres, S., Garbelotto, M., Hansen, E. M., and Rizzo, D. M. 2003. Sudden Oak Death and Associated Diseases Caused by *Phytophthora ramorum*. Plant Health Progress 4:12.

Davidson, J. M., Wickland, A. C., Patterson, H. A., Falk, K. R., and Rizzo, D. M. 2005. Transmission of *Phytophthora ramorum* in mixed-evergreen forest in California. Phytopathology 95:587–596.

Elliott, M., Sumampong, G., Varga, A., Shamoun, S. F., James, D., Masri, S., and Grünwald, N. J. 2011. Phenotypic differences among three clonal lineages of *Phytophthora ramorum*. Forest Pathology 41:7–14.

Englander, L., Browning, M., and Tooley, P. W. 2006. Growth and sporulation of *Phytophthora ramorum* in vitro in response to temperature and light. Mycologia 98:365–373.

Ferrari, S., and Cribari-Neto, F. 2004. Beta Regression for Modelling Rates and Proportions. Journal of Applied Statistics 31:799–815.

Fox, J., and Weisberg, S. 2018. An R Companion to Applied Regression. SAGE Publications.

Franceschini, S., Webber, J. F., Sancisi-Frey, S., and Brasier, C. M. 2014. Gene × environment tests discriminate the new EU2 evolutionary lineage of *Phytophthora ramorum* and indicate that it is adaptively different. Forest Pathology 44:219–232.

Garbelotto, M., Schmidt, D., and Popenuck, T. 2020. Pathogenicity and infectivity of *Phytophthora ramorum* vary depending on host species, infected plant part, inoculum potential, pathogen genotype, and temperature. Plant Pathol. 70:287–304.

Garbelotto, M., Svihra, P., and Rizzo, D. M. 2001. New pests and diseases: Sudden oak death syndrome fells 3 oak species. Cal. Ag. 55:9–19.

Goheen, E. M., Hansen, E. M., Kanaskie, A., McWilliams, M. G., Osterbauer, N., and Sutton, W. 2002. Sudden Oak Death Caused by *Phytophthora ramorum* in Oregon. Plant Disease 86:441–441.

Hamelin, R. C., Bilodeau, G. J., Heinzelmann, R., Hrywkiw, K., Capron, A., Dort, E., Dale, A. L., Giroux, E., Kus, S., Carleson, N. C., Grünwald, N. J., and Feau, N. 2022. Genomic biosurveillance detects a sexual hybrid in the sudden oak death pathogen. Commun. Bio. 5:1–8.

Hansen, E. M. H. M., Kanaskie, A. K., Prospero, S. P., McWilliams, M. M., Goheen, E. M. G. M., Osterbauer, N. O., Reeser, P. R., and Sutton, W. S. 2008. Epidemiology of *Phytophthora ramorum* in Oregon tanoak forests. Can. J. For. Res. 38:1133–1143.

Kleiber, C., and Zeileis, A. 2008. Applied Econometrics with R. Springer Science & Business Media.

Lenth, R., Singmann, H., Love, J., Buerkner, P. and Herve, M., 2019. Emmeans: estimated marginal means, aka least-squares means (Version 1.3. 4). Emmeans Estimate Marg Means Aka Least-Sq Means, 4.

Lamour, K. H., Mudge, J., Gobena, D., Hurtado-Gonzales, O. P., Schmutz, J., Kuo, A., Miller, N. A., Rice, B. J., Raffaele, S., Cano, L. M., Bharti, A. K., Donahoo, R. S., Finley, S., Huitema, E., Hulvey, J., Platt, D., Salamov, A., Savidor, A., Sharma, R., Stam, R., Storey, D., Thines, M., Win, J., Haas, B. J., Dinwiddie, D. L., Jenkins, J., Knight, J. R., Affourtit, J. P., Han, C. S., Chertkov, O., Lindquist, E. A., Detter, C., Grigoriev, I. V., Kamoun, S., and Kingsmore, S. F. 2012. Genome Sequencing and Mapping Reveal Loss of Heterozygosity as a Mechanism for Rapid Adaptation in the Vegetable Pathogen *Phytophthora capsici*. Mol. Plant-Microbe Interact. 25:1350–1360.

Mandegar, M. A., and Otto, S. P. 2007. Mitotic recombination counteracts the benefits of genetic segregation. Proc. Biol. Sci. 274:1301–1307.

Manter, D. K., Kolodny, E. H., Hansen, E. M., and Parke, J. L. 2010. Virulence, sporulation, and elicitin production in three clonal lineages of *Phytophthora ramorum*. Physiol. Mol. Plant Pathol. 74:317–322.

O’Hanlon, R., Choiseul, J., Grogan, H., and Brennan, J. M. 2017. In-vitro characterisation of the four lineages of *Phytophthora ramorum*. Eur J Plant Pathol. 147:517–525.

Pachauri, R.K., Allen, M.R., Barros, V.R., Broome, J., Cramer, W., Christ, R., Church, J.A., Clarke, L., Dahe, Q., Dasgupta, P. and Dubash, N.K., 2014. Climate change 2014: synthesis report. Contribution of Working Groups I, II and III to the fifth assessment report of the Intergovernmental Panel on Climate Change. Ipcc.

Peterson, E., Parke, J., and Navarro, S. 2020. Comparative epidemiology of NA1 and EU1 *Phytophthora ramorum isolates* From Curry County, OR. Proceedings of the Seventh Sudden Oak Death Science and Management Symposium: Healthy Plants in a World with *Phytophthora*. Gen. Tech. Rep. PSW-GTR-268. 268:94–95.

Prospero, S., Hansen, E. M., Grünwald, N. J., and Winton, L. M. 2007. Population dynamics of the sudden oak death pathogen *Phytophthora ramorum* in Oregon from 2001 to 2004: Population dynamics of *P. ramorum* in Oregon. Molecular Ecology 16:2958–2973.

Rizzo, D. M., and Garbelotto, M. 2003. Sudden oak death: endangering California and Oregon forest ecosystems. Front. Ecol. Environ. 1:197–204.

Rizzo, D. M., Garbelotto, M., Davidson, J. M., Slaughter, G. W., and Koike, S. T. 2002. *Phytophthora ramorum* as the Cause of Extensive Mortality of *Quercus spp*. and *Lithocarpus densiflorus* in California. Plant Disease 86:205–214.

Søndreli, K. L., Kanaskie, A., Navarro, S. M., Reeser, P., and LeBoldus, J. M. 2021. Characterizing the variation in aggressiveness and sporulation of the NA1 and EU1 lineages of *Phytophthora ramorum* in Oregon. Plant Pathology 70:1342–1353.

Tvan den Brand, T. 2021. ggh4x: Hacks for ‘ggplot2’. R Package Version 0.2. 1.

Venables, W. N., and Ripley, B. D. 2013. Modern Applied Statistics with S. Springer Science & Business Media.

Venette, R. C., and Cohen, S. D. 2006. Potential climatic suitability for establishment of *Phytophthora ramorum* within the contiguous United States. Forest Ecology and Management 231:18–26.

Vercauteren, A., De Dobbelaere, I., Van Bockstaele, E., Maes, M., and Heungens, K. 2011. Genotypic and phenotypic characterization of the European A2 isolates of *Phytophthora ramorum*. Eur. J. Plant Pathol. 129:621–635.

Werres, S., and Kaminski, K. 2005. Characterisation of European and North American *Phytophthora ramorum* isolates due to their morphology and mating behaviour in vitro with heterothallic *Phytophthora* species. Mycol. Res. 109:860–871.

Werres, S., Marwitz, R., Veld, W. A. M. I., Cock, A. W. A. M. D., Bonants, P. J. M., Weerdt, M. D., Themann, K., Ilieva, E., and Baayen, R. P. 2001. *Phytophthora* ramorum sp. nov., a new pathogen on Rhododendron and Viburnum. Mycol. Res. 105:1155–1165.

Wesela, W. & Randall-Schadel, B. 2020. APHIS List 1 of Regulated Hosts and Plants Proven or Associated with *Phytophthora ramorum*. https://www.aphis.usda.gov/plant_health/plant_pest_info/pram/downloads/pdf_files/usdaprlist.pdf (accessed 26 January 2021).

Wickham, H., Averick, M., Bryan, J., Chang, W., McGowan, L., François, R., Grolemund, G., Hayes, A., Henry, L., Hester, J., Kuhn, M., Pedersen, T., Miller, E., Bache, S., Müller, K., Ooms, J., Robinson, D., Seidel, D., Spinu, V., Takahashi, K., Vaughan, D., Wilke, C., Woo, K., and Yutani, H. 2019. Welcome to the Tidyverse. JOSS 4:1686. 10.21105/joss.01686.

